# Probata: benchmarking protein language models for protein retrieval using experimentally supported activities

**DOI:** 10.64898/2026.12.16.774509

**Authors:** Troels Holger Vaaben, Morten Otto Alexander Sommer

## Abstract

Identifying additional proteins with a known activity can reveal alternatives with higher catalytic efficiency, greater thermal stability or different substrate preferences. Protein language models (PLMs) learn representations of protein sequences that capture structural and functional information, offering a complementary approach to conventional sequence similarity searches. However, whether PLMs improve activity-directed protein retrieval over BLAST and how best to use their representations for this purpose remain unclear. Here, we introduce Probata, a curated benchmark linking 544 protein sequences to experimental evidence of activity across seven endpoints in four collections. We compared four PLM encoders and PLMSearch with BLAST by measuring recovery of held-out targets among the first 25 candidates ranked against a background of 96,244 proteins. Combining multiple reference matches improved both BLAST and PLM retrieval. Following whitening and reference-score aggregation, all four PLMs outperformed BLAST on average, with ESM-C achieving 71.7% mean normalized recovery@25 compared with 57.7% for BLAST. Whitening improved recovery in all four collections for ESM-C and ProstT5, the two encoders with the most anisotropic embeddings. The advantage of PLMs extended to searches with few known examples and searches lacking close sequence relatives. With only one characterized protein available as a reference, all four whitened PLMs recovered more targets on average than BLAST. When references were restricted to less than 30% global sequence identity, PLMs recovered approximately twice as many targets as BLAST across individual target searches. These findings highlight the potential of PLMs to identify proteins with a desired activity even when few characterized examples are available or known relatives are evolutionarily distant. Probata provides a resource for evaluating activity-directed protein retrieval and comparing how PLM representations are used across diverse activities.

## Introduction

Searching sequence databases for proteins with a known activity can identify alternatives better suited to a particular application. Enzymes that catalyse the same reaction can differ in thermal stability, pH dependence and substrate preference [1,2], while fluorescent proteins differ in their spectra, brightness and photostability [3]. For example, the VenusMine search for alternatives to IsPETase identified KbPETase, which degraded polyethylene terephthalate film and had a melting temperature 32 °C higher than that of IsPETase [4]. Before such properties can be compared experimentally, the first step is to identify other proteins likely to retain the desired activity. We refer to this task as activity-directed protein retrieval.

Genome sequencing has greatly expanded the sequence collections available for such searches, but experimental characterization has not kept pace [5]. In UniProtKB release 2025_01, only 572,970 of 253 million entries (0.2%) had been manually reviewed in Swiss-Prot [6]. Even a manually reviewed entry can carry an activity assignment inferred from a related protein [5]. With so many sequences available and so few characterized experimentally, the choice of which proteins to test falls largely to the search procedure.

Sequence similarity searches such as BLAST rank candidates by aligning their sequences to those of characterized proteins [7,8]. Related proteins can differ in activity, however, and sequence divergence can obscure a relationship even when structural similarities remain [9–12]. Comparisons of three-dimensional structures have identified functions subsequently confirmed by experiment [13–15]. Protein language models (PLMs) learn representations of protein sequences that capture evolutionary, structural and functional information [16–19]. Comparing these representations, or embeddings, offers a complementary way to identify proteins that share an activity. The information available to a model during training differs among encoders. Whereas sequence-only models learn from amino acid sequences, ProstT5 also learns to translate between amino acid sequences and a structural alphabet that describes the local three-dimensional environment of each residue [20].

Protein embeddings have been evaluated for large-scale sequence search [21] and are used by PLM-Search and pLM-BLAST to detect distant homologues [22,23]. Other approaches train representations specifically for retrieval or functional prediction [24–27]. In one remote-homology benchmark, PLMs outperformed sequence alignment overall, although a profile hidden Markov model matched or exceeded most PLMs at the superfamily level [28]. For prediction of Enzyme Commission numbers, classifiers fitted to frozen embeddings matched BLAST on in-distribution proteins and surpassed it on evolutionarily distant proteomes [29]. How well these findings extend to an experimental screen is less clear. Some comparisons focus on a particular group of proteins, such as hydrogenases [30], or on a single prediction task, such as transferring Gene Ontology annotations [8] or predicting enzyme classes [29]. Functional annotations used for evaluation can themselves be inferred from sequence similarity [5,31], although excluding inferred annotations had little effect on method rankings in one comparison [31]. These studies leave open which search procedures consistently recover proteins with experimental evidence for the desired activity across different biological functions when only a short list can be tested.

Addressing these limitations requires benchmarks that span multiple activities and link each protein sequence to the experimental evidence supporting its activity. Activity demonstrated for a fragment, a processed peptide or an engineered construct may not extend to a related sequence. Benchmarks assembled from database annotations can also introduce circularity. A method that recovers an annotated protein may be reproducing the homology inference that produced the annotation rather than predicting the activity [5,31,32]. Tracing labels to experimental evidence reduces this circularity at the cost of making benchmarks smaller and harder to build. Shared functional domains and engineering lineages can also connect reference and target proteins even after exact duplicates have been removed. Finally, comparisons across activities are needed to distinguish a broadly useful search procedure from one that performs well in a particular collection.

Retrieval also depends on how the available reference proteins are used. Combining several reference hits can improve the transfer of functional annotations [8]. For both BLAST and embedding searches, a candidate can likewise be ranked by its strongest match or by combining scores across several references. For PLMs, the geometry of the embedding space also affects which matches score highly. Protein embeddings often vary more strongly along some directions than others, a property known as anisotropy [33]. Whitening rescales these directions and improved remote-homology retrieval for most encoders in a previous benchmark [34]. That evaluation scored the single nearest neighbour against family, superfamily and fold labels. It left open how whitening affects retrieval of proteins with a measured activity when several reference matches contribute to each candidate’s score.

Here, we introduce Probata, a curated benchmark linking 544 sequences to experimental evidence across four collections and seven activity endpoints (Fig. 1). We held related sequences and constructs out together and ranked targets against a shared background of proteins unlabelled for the activity in question. We compared BLAST and PLMSearch with direct searches and fitted classifiers based on four frozen PLM encoders. We varied the number of reference matches contributing to each candidate’s score and compared recovery before and after whitening for each encoder and activity. We separately tested how recovery changed when few references were available and when close relatives were excluded for each target.

**Figure 1.**
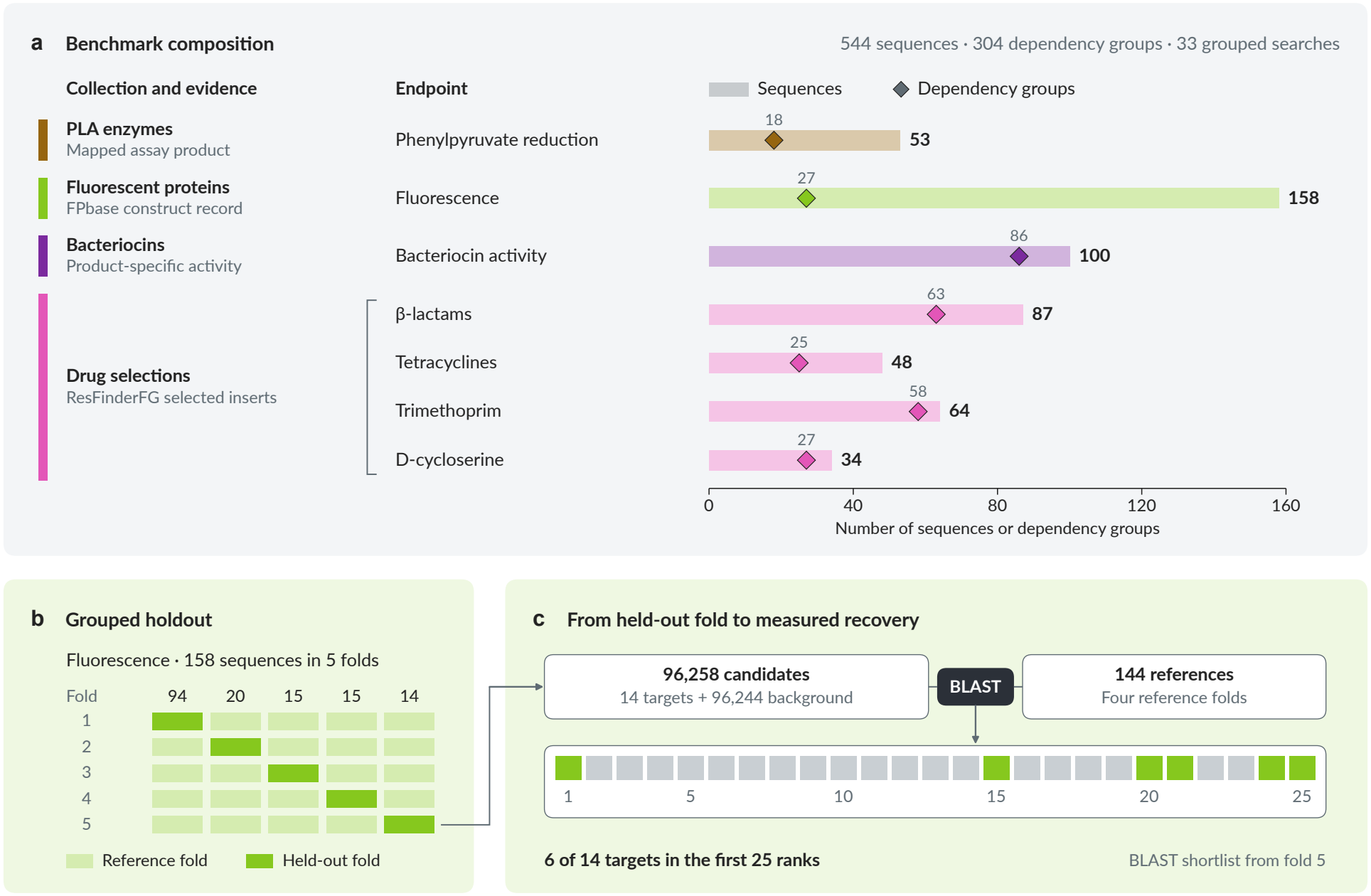
Benchmark construction and one held-out fluorescence search. **a**, Sequence counts (bars) and dependency groups (diamonds) for the seven endpoints, each collection in the colour that identifies it in Figures 1 to 4. **b**, Grouped holdout of the fluorescence collection: each row holds out one of the five folds (dark) and uses the other four as references (pale). In the fifth fold, 144 constructs serve as references and 14 are held out as targets. **c**, BLAST ranks those targets alongside the Swiss-Prot background; six of the 14 (green) reach the first 25 positions.

## Results

### Probata links 544 protein sequences to experimental evidence of activity

To evaluate whether a search retrieves proteins with a desired activity, we needed to trace each target to an experiment and establish which protein or construct had been tested. Probata links 544 sequences to activity evidence across four collections: phenylpyruvate reduction to phenyllactate (PLA), fluorescence, bacteriocin activity and antibiotic-resistance selections (Fig. 1a). The records identify the tested material, including instances where activity was measured for a mature product, a complex or a selected clone. Examples include the assayed CtBP2 fragment [35], fluorescent constructs documented in FPbase [3] and proteins attributed to functional selections [36] (Table S1).

Related constructs can carry the same evidence into both sides of a comparison. For example, GCaMP2 and its fluorescent EGFP module could supply much the same match if they fell on opposite sides of a split [37]. We kept each of the 304 dependency groups intact across 33 searches (Fig. 1b,c). Each method then faced the same practical task: to place held-out targets among the first 25 candidates in a search against 96,244 background proteins of unknown activity.

### Combining multiple reference matches improves retrieval for both BLAST and PLMs

A candidate may resemble several characterized proteins. We therefore compared ranking by the single strongest match with averaging several reference scores. We measured the share of attainable targets recovered in the first 25 places and weighted the four collections equally. For fluorescence, even a perfect ranking could recover only 89 of 158 targets across the five shortlists.

With single-best-match scoring, ESM-1b led at 58.4%, compared with 40.1% for BLAST (Fig. 2d). PLMSearch reached 56.7% under its released scoring and domain rules [22]. Averaging seven alignment scores raised BLAST to 57.7% (Fig. 3h), almost matching ESM-1b’s single-best-match result. Pooling also improved every encoder’s mean, with ProtT5 reaching 66.1% using four matches (Fig. 2f). Thus, much of ESM-1b’s initial lead could be recovered by changing how BLAST used the references, while the strongest pooled embedding search still recovered more targets on average.

**Figure 2.**
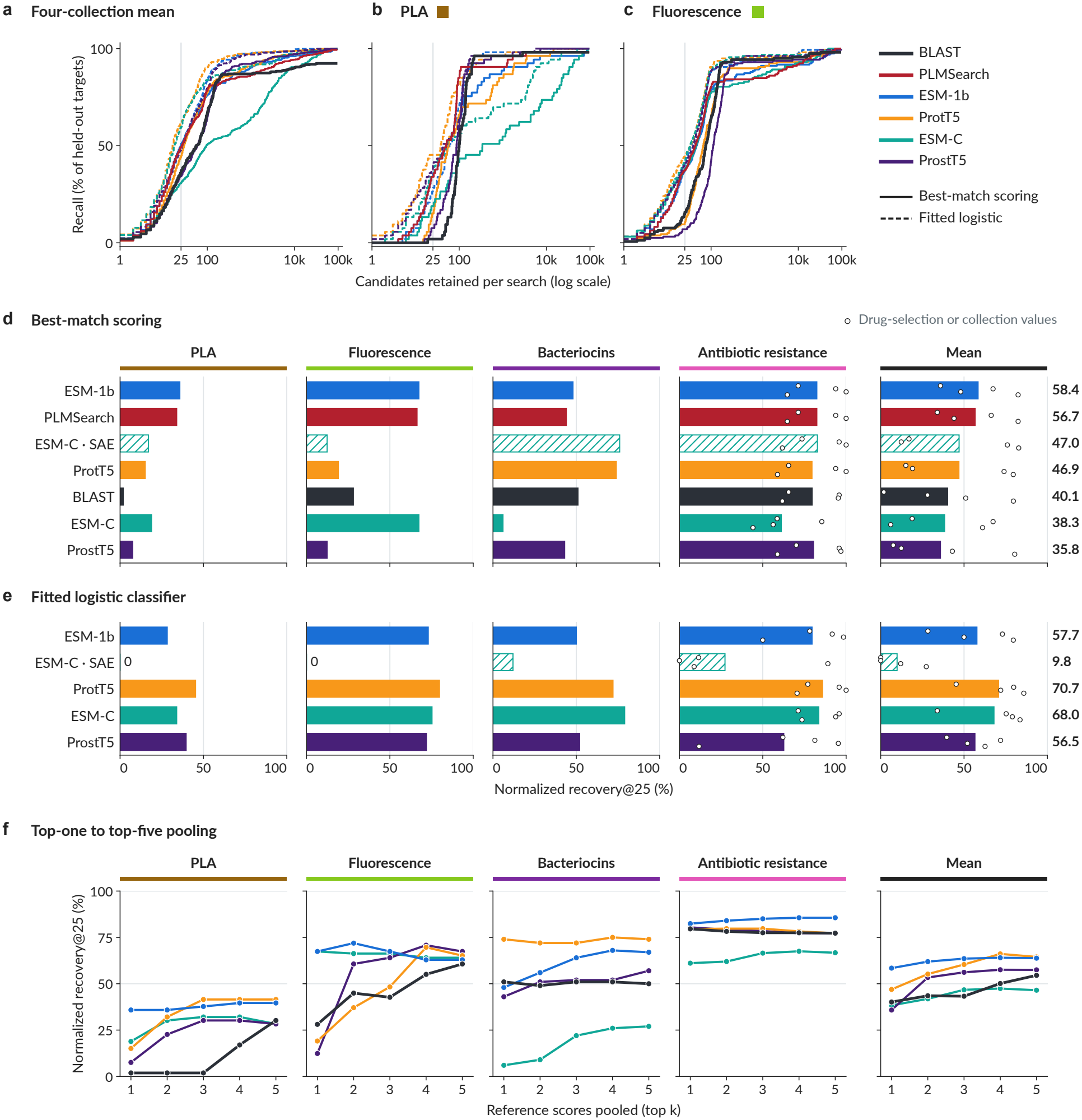
Recovery by scoring rule and number of pooled reference scores. One colour identifies each search method throughout Figures 2–4. **a–c**, Full recovery curves for direct search (solid lines) and fitted logistic classifiers (dashed lines). The grey line marks depth 25. Panels **a–c** show ordinary recall, so values at depth 25 can differ from normalized recovery@25 in **d–f**. For fluorescence, ordinary recall uses all 158 targets and normalized recovery uses the 89 attainable across five shortlists. For each other endpoint the denominator is its target count. The resistance collection gives equal weight to its four drug-specific selections. **d**,**e**, Direct search and fitted classifiers, respectively. The final column gives equal weight to all four collections. BLAST and PLMSearch use direct scoring. SAE denotes features from the ESM-C sparse autoencoder. **f**, Recovery when the strongest one to five reference scores are averaged for each candidate. All four encoders use the same targets, references and candidate background.

**Figure 3.**
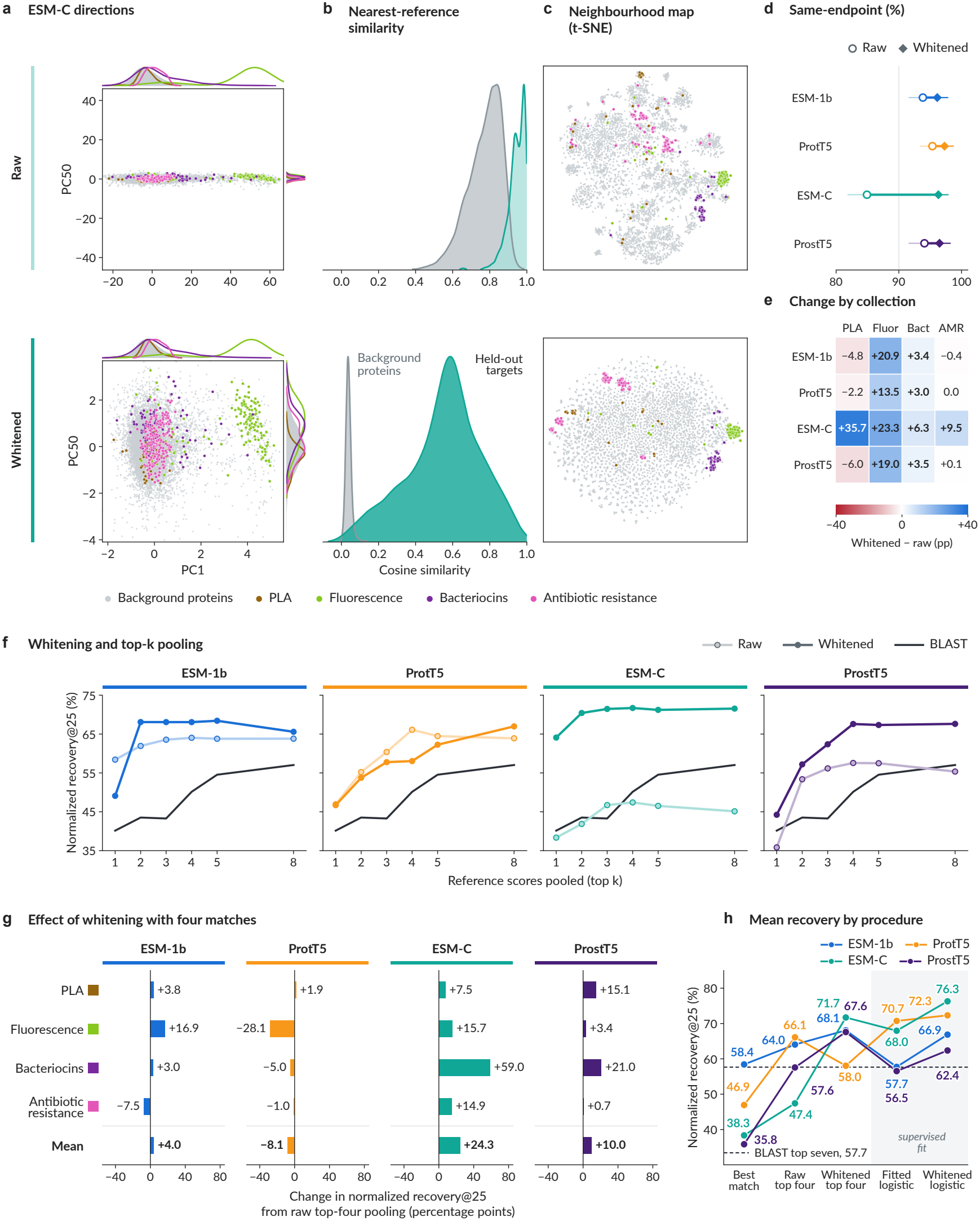
Whitening changes embedding geometry, neighbourhoods and retrieval. **a–c**, Raw (upper) and whitened (lower) ESM-C embeddings. Background proteins are grey. Targets are coloured by collection in **a** and **c** and pooled in **b. a**, Background PCs 1 and 50 with marginal densities. **b**, Nearest-reference cosine similarity. **c**, t-SNE using cosine distance. **d**, Same-endpoint share among ten catalogue neighbours, excluding the anchor’s dependency group; raw circles and whitened diamonds, with 95% group-bootstrap intervals. **e**, Changes by collection (percentage points); bold values have paired intervals excluding zero. Fluor, fluorescence; Bact, bacteriocins; AMR, resistance. Each group has equal weight within its displayed scope. **f**, Mean normalized recovery@25 across the four collections as the number of reference scores averaged per candidate increases. **g**, Change in normalized recovery@25 after whitening, in percentage points, for each collection and the four-collection mean. Bold values indicate the four-collection mean. Both searches average the four highest cosine similarities per candidate. **h**, Mean normalized recovery@25 for five scoring procedures. Shading indicates fitted logistic classifiers. The dashed line marks BLAST with seven pooled scores. Retrieval uses equal collection weights. After whitening, the proportions of raw neighbours retained were 71.1% (68.5–73.4), 76.7% (74.5–78.6), 53.0% (50.1–55.9) and 69.6% (66.8–72.2) for ESM-1b, ProtT5, ESM-C and ProstT5, respectively (95% paired group-bootstrap intervals).

A sparse autoencoder represents each protein through a subset of active features [38]. We tested whether similarity in those features made proteins with the same activity easier to retrieve with ESM-C. Sparse features raised mean best-match recovery from 38.3% to 47.0%, yet recovery with a fitted classifier fell from 68.0% to 9.8% (Fig. 2d,e). For fluorescence, best-match recovery fell from 67.4% to 12.4%. The sparse and dense features came from different layers, so layer choice could contribute to this difference. Sparse features therefore offered an advantage for one way of scoring ESM-C, with no corresponding benefit when a classifier learned the score.

ESM-C showed the largest contrast between direct and fitted scoring. Its closest-match search recovered 38.3% on average, yet a logistic classifier fitted to the same embeddings recovered 68.0%. The contrast suggested that the raw cosine score was missing information useful for retrieval.

### Whitening improves retrieval most for the two most anisotropic protein language models

The gap between raw and fitted ESM-C led us to examine which directions dominated its embedding space. The first five principal components explained 56.8% of the variance in ESM-C’s background embeddings, compared with 24.2% for ProtT5 (Table S2). If those directions dominated the cosine score, rescaling them might help recover targets that raw ESM-C overlooked. We estimated the covariance from the unlabelled background, whitened the embeddings and examined how the nearest neighbours of each protein changed (Fig. 3a–e).

Among the ten nearest neighbours of fluorescent proteins in Probata, the proportion that were themselves fluorescent increased from 73.3% to 86.8% after whitening ProtT5 embeddings (a gain of 13.5 percentage points, Fig. 3e). To establish whether closer grouping of known proteins improved retrieval, we repeated the searches against the full background of 96,244 proteins.

To determine how many reference matches to combine, we compared recovery as we averaged progressively more of each candidate’s strongest matches before and after whitening (Fig. 3f). Each search used the same set of reference proteins throughout. After whitening, mean recovery with four matches was within 0.4 percentage points of the highest value shown for each of ESM-1b, ESM-C and ProstT5. ProtT5 continued to improve, from 58.0% with four matches to 67.0% with eight. We therefore used four matches as a common basis for comparing whitening across encoders and activities.

With four-match pooling, whitening improved recovery in all four collections for ESM-C and ProstT5, the two encoders with the most concentrated variance (Fig. 3g). Mean normalized recovery@25 rose from 47.4% to 71.7% for ESM-C and from 57.6% to 67.6% for ProstT5. ESM-1b gained 4.0 percentage points on average, whereas ProtT5 fell from 66.1% to 58.0%. For fluorescence, ProtT5 recovery fell from 69.7% to 41.6% despite the increased proportion of fluorescent neighbours within Probata. Improved clustering of functionally related proteins therefore did not necessarily translate into better retrieval from a large sequence database.

The leading encoder changed from ESM-1b with best-match scoring to ProtT5 with raw four-match pooling and ESM-C after whitening (Fig. 3h). With four-match pooling, whitened ESM-C and ESM-1b each exceeded seven-match BLAST in every collection (Fig. S3c). To test whether fitting a classifier already compensated for differences in embedding geometry, we also whitened the embeddings before fitting logistic classifiers. Mean recovery increased for all four encoders, with ESM-C reaching 76.3%, the highest mean observed. For ESM-C, the gain from whitening was 24.3 percentage points with four-match pooling (95% interval 18.4–34.7) and 8.3 points with logistic fitting (2.8–16.3).

### PLMs outperform BLAST when characterized proteins are scarce or distantly related

For many protein families, experimental evidence of a particular activity is limited to a small number of characterized members [5]. This scarcity may favour PLM-based retrieval because embeddings capture evolutionary, structural and functional information learned from large sequence collections [16–18]. To simulate searches for activities with few characterized examples, we randomly selected one to five reference proteins for each search and measured recovery of additional proteins with the same activity. Because some reference proteins are more informative than others, we repeated the sampling 100 times at each reference-set size, drawing the proteins afresh each time. Within each draw, BLAST and all four PLMs used the same reference proteins (Fig. S1).

With only one known example, mean normalized recovery@25 across the four collections ranged from 39.5% to 42.7% for the four whitened PLMs, compared with 32.4% for BLAST. All four continued to outperform BLAST on average as the number of known examples increased from one to five. The advantage varied by activity. With a single reference, BLAST recovered 58.4% of attainable fluorescence targets, compared with 43.6–45.7% for the raw encoders (Fig. S1c) and 48.1–52.0% after whitening (not shown).

Related proteins can retain the same activity as their sequences diverge, and unrelated proteins can independently evolve the same activity through convergent evolution [39]. Exploring this sequence diversity may reveal proteins with useful differences in biochemical properties. For example, a screen of phylogenetically diverse tryptophanases identified enzymes with different thermal stabilities, temperature optima and pH optima [40]. As sequence identity decreases, conventional alignment methods become less sensitive [11]. PLMs may retain information about evolutionary, structural and functional relationships that are difficult to detect by sequence alignment alone [16–19].

To test whether PLMs could recover proteins with the desired activity in the absence of close sequence matches, we restricted each target’s references to proteins sharing less than 30% global sequence identity with it (Fig. 4). We ranked each target separately and compared recovery with a randomly drawn reference set of the same size to account for the reduction in reference number. Twenty targets had no eligible distant reference and counted as misses.

**Figure 4.**
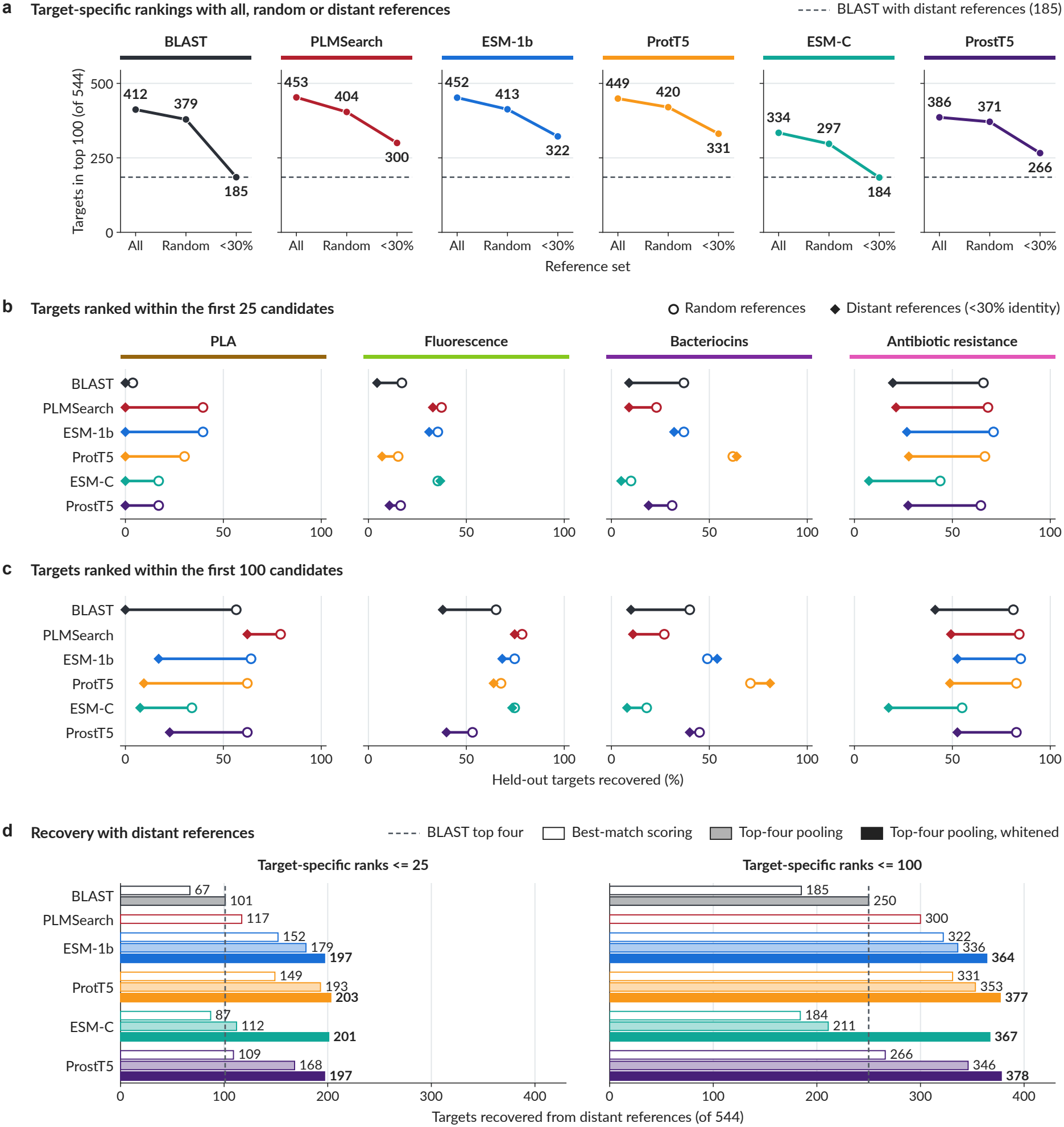
Recovery with and without close references on the shared background. **a**, Held-out targets recovered at depth 100 with all permitted references, with a random subset, or with references below 30% global sequence identity. Panels **a–c** show one random draw per target, matched in size to its distant reference set. The ranges in the text summarize 100 draws. The horizontal dashed line marks best-match BLAST recovery with distant references (185 targets). **b**,**c**, Recall at depths 25 and 100 by method and collection. An open circle marks recovery with random references and a filled diamond marks recovery with distant references. A leftward shift indicates fewer targets recovered after close references were withheld. The four drug-specific selections receive equal weight within resistance. Panels **a–c** use best-match scoring. Each target has its own reference set and ranking, so percentages use all held-out targets in the endpoint. **d**, Distant-reference recovery under best-match scoring, top-four pooling and whitened top-four pooling. The vertical dashed lines mark BLAST recovery with top-four pooling at depths 25 and 100 (101 and 250 targets, respectively). BLAST pools bit scores and PLMSearch uses its released scoring. Whole-cohort counts include all 544 targets. At depth 25, whitened top-four pooling exceeded top-four BLAST by 17.6 (3.2–35.5), 18.8 (4.8–39.8), 18.4 (−1.4–39.3) and 17.6 (4.7–34.9) percentage points for ESM-1b, ProtT5, ESM-C and ProstT5, respectively (95% paired endpoint-bootstrap intervals).

Fluorescence showed the clearest difference. Best-match BLAST placed seven targets in their respective top 25 with distant references, below the 24–41 recovered across 100 size-matched random draws. ESM-C placed 58 targets in the top 25, within its random-draw range of 51–64. In contrast, none of the raw best-match methods recovered a phenylpyruvate-reduction target at that depth with distant references.

Across Probata, the four whitened encoders with four-match pooling recovered 197–203 of 544 targets in their respective top 25, compared with 101 for four-match BLAST (Fig. 4d). The paired 95% endpoint-bootstrap interval for the difference included zero for ESM-C and excluded zero for the other three encoders. Embedding search therefore recovered more activity-linked targets overall when the available references were distant. The size of that advantage varied among activities.

## Discussion

Protein language models improved the retrieval of proteins with experimentally supported activities across diverse biological functions. Their advantage over BLAST extended to searches with few characterized examples and searches in which closely related reference proteins were unavailable. However, the extent of this advantage depended considerably on how protein representations and reference information were used. Combining evidence from multiple references and accounting for the geometry of the embedding space improved retrieval across several encoders and activities. These findings suggest that substantial gains in activity-directed protein retrieval can be achieved through the use of existing protein language models.

Probata complements existing benchmarks by addressing an earlier stage of protein discovery. Benchmarks such as ProteinGym [41] and FLIP [42] evaluate the prediction of fitness differences among protein variants, whereas CARE evaluates enzyme classification and the retrieval of enzyme classes from chemical reactions [43]. In many applications, however, the choice of which naturally occurring proteins to characterize precedes any attempt to improve their properties through engineering. Probata evaluates this choice by measuring how many proteins with experimental evidence for a desired activity can be recovered within a limited screening budget. Including several activities also allows us to distinguish improvements that extend across biological functions from those that depend on the particular proteins being sought.

One of the most consequential choices in our comparison was how to combine information from several characterized proteins. The substantial advantage of ESM-1b over BLAST when both used their single closest match almost disappeared when BLAST combined evidence from multiple references. Averaging reference scores also improved mean recovery for all four PLMs. Previous work on embedding-based function prediction found little improvement from transferring Gene Ontology annotations from several neighbours compared with the closest neighbour alone [44]. An important distinction is that transferring the combined annotations of several proteins introduces additional functional assignments, whereas averaging their similarity scores provides additional evidence for a single activity. Our findings suggest that the latter can substantially improve retrieval and that comparisons between PLMs and conventional sequence searches should account for how both methods use the available reference information.

The relative performance of the four PLMs also changed with the way their embeddings were processed. ProtT5 achieved the highest mean recovery when averaging four reference matches in the original embedding space, whereas ESM-C performed best following whitening. Previous studies have shown that the choice of how residue representations are combined [45] and how pretrained representations are adapted to downstream tasks [46] can substantially influence PLM performance. Here, whitening alone increased mean recovery for ESM-C by 24.3 percentage points, exceeding the difference between the best and worst performing encoders under the same pooling procedure before whitening. Consequently, conclusions about which PLM is best suited to protein retrieval may depend as much on how its representations are used as on the choice of model.

ESM-C and ProstT5, the two encoders with the most anisotropic representations, benefited most from whitening, with improvements across all four collections. One possible explanation is that directions accounting for a large fraction of the variation among protein embeddings dominate similarity calculations even when they carry little information about the activity of interest. Reducing their contribution may allow other features associated with activity to contribute more strongly to retrieval. The benefit of whitening also extended to fitted classifiers, improving mean recovery for all four encoders. However, anisotropy alone is unlikely to explain the response to whitening. The most anisotropic encoder in a previous comparison of remote homology retrieval did not show the largest improvement [34], and whitening reduced direct retrieval performance for ProtT5 in our comparison. Establishing which properties of an embedding space predict the benefit of whitening could help guide the use of new PLMs as they become available.

The fluorescence results for ProtT5 illustrate a further difficulty in evaluating protein representations. Following whitening, fluorescent proteins were more frequently surrounded by other fluorescent proteins within the curated catalogue, yet substantially fewer were recovered from the full search background. This distinction is particularly relevant to protein discovery, where characterized examples typically constitute a small fraction of the sequences being searched. Even a substantial improvement in the separation of known activities may have little practical value if other proteins in the database receive similarly high scores. Evaluating retrieval against a large and diverse sequence background is therefore essential to understanding how improvements in protein representations translate into experimental candidate selection.

The ability to identify additional proteins from a small number of characterized examples is particularly relevant to the study of poorly characterized protein families. For recently discovered activities, establishing sufficiently large training sets for supervised prediction may itself require considerable experimental effort. In our comparison, all four whitened PLMs outperformed BLAST on average with only a single characterized reference, without requiring activity-specific training. This suggests that PLMs could be useful early in the characterization of a new activity, when additional examples are needed to establish its distribution and functional diversity. The benefit nevertheless varied with the activity. For fluorescence, BLAST recovered more targets from a single randomly selected reference than any of the four PLMs, suggesting that the usefulness of a limited reference set also depends on how closely its members resemble the proteins being sought.

The advantage of PLMs became particularly apparent when closely related reference proteins were unavailable. With references restricted to less than 30% global sequence identity, the four whitened PLMs recovered approximately twice as many targets as BLAST across individual target searches. The ability to recover more divergent proteins may be especially valuable when searching for alternatives with different biochemical properties. Previous efforts to explore enzyme diversity have deliberately sampled distinct regions of sequence space to increase the range of activities and properties available for experimental characterization. For example, family-wide screening of flavin-dependent halogenases identified enzymes with complementary regioselectivities and previously unexplored substrate preferences [47]. Similarly, screening across distinct sequence clusters of iron-dependent enzymes has been used to explore a broader range of substrates [48]. PLM-based retrieval could complement these approaches by identifying more divergent candidates that retain the desired activity. Whether this translates into greater diversity in properties such as thermal stability, substrate preference or catalytic efficiency remains to be established experimentally.

Several limitations should be considered when interpreting these results. Probata covers four collections, and the activities represented constitute only a small fraction of protein functional diversity. The benchmark results informed our choice of four matches for PLMs, seven for BLAST and a shortlist of 25 candidates. The suitability of these choices for other activities remains to be evaluated. Historical reliance on sequence similarity searches to identify proteins for experimental characterization may also have enriched the available literature for proteins readily recovered by conventional alignment methods. Conversely, exposure to benchmark sequences during PLM pretraining could favour embedding-based searches. The extent to which either influenced the present comparison is unknown.

A further limitation is the scarcity of experimentally established negatives, a problem shared with other benchmarks of protein function prediction [49]. Proteins in the search background may possess the desired activity without having been characterized for it. Retrieving such a protein would occupy a position in the shortlist without contributing to measured recovery. Consequently, the relative performance of the methods in recovering known targets may differ from their relative experimental hit rates. A prospective comparison in which equal numbers of candidates selected by each method are tested for both the desired activity and properties of practical interest would establish how the improvements observed here translate into experimental discovery.

Our results support the use of protein language models to identify additional proteins with a desired activity, particularly when experimentally characterized examples are scarce or close sequence relatives are unavailable. Combining information from several references and accounting for the geometry of protein representations substantially improved retrieval without requiring further model training. As new protein language models continue to emerge, establishing how best to use their representations may be as important as developing the models themselves. Probata provides a resource for evaluating these advances across experimentally supported activities and guiding the selection of proteins for experimental characterization.

## Methods

### Activity evidence and benchmark construction

Proteins were included if the activity assignment could be traced to an experiment. The Probata evidence table (evidence.tsv) [50] records the source, the material tested and its relationship to each sequence. For phenylpyruvate reduction, the evidence concerned the enzyme or fragment assayed. For fluorescence, the construct tested and any dependence on a cofactor or fusion partner were identified from FPbase [3] and the original reports. Bacteriocin activity could require processing of a precursor or the presence of a partner peptide. Each ResFinderFG entry [36] was linked to experimental evidence of resistance to the corresponding antibiotic. Where the experiment established resistance for a clone or pool of inserts, the individual gene was assigned by annotation.

Identical sequences were counted once. For fluorescence, representatives were selected such that each sequence shared at least 90% identity with its representative over at least 80% of both sequences. Related sequences, constructs with shared components and members of the same engineering lineage were grouped to prevent their use as references for one another.

### Reference proteins and candidate pools

The 304 groups were assigned to folds within each of the seven activity endpoints. In each of 33 searches, one fold served as the target set and the remaining folds for that endpoint supplied the reference proteins (Fig. 1). The held-out targets were ranked together with the same background proteins in every search.

A sample of 100,000 distinct canonical, non-fragment sequences was drawn across taxa from Swiss-Prot release 2026_03, excluding exact matches to benchmark proteins and controls. A length limit of 1,022 residues retained 96,244 background proteins and all 544 targets. Background proteins were treated as unlabelled for the activity under study.

### Ranking candidates by similarity

Each candidate–reference pair was scored using BLAST bit scores [7] or cosine similarity between protein embeddings. Embeddings were obtained from four frozen encoders, ESM-1b 650M [17], ProtT5 XL [18], ESM-C 6B [16] and ProstT5 [20]. For each protein, final-layer vectors were averaged across amino acid residues, excluding special tokens and padding. ProstT5 received amino acid sequences with the `<AA2fold>` prefix. Residue features from Biohub’s ESM-C 6B layer-60 sparse autoencoder [16,51] were also averaged across each protein. The autoencoder retains up to 64 of 16,384 features per residue.

Candidates were ranked by their highest score or the mean of their highest scores. Results are reported for up to eight matches. In four-match pooling, the four best matches could differ between candidates. If fewer references were available, all scores were averaged. Unreported BLAST matches counted as zero.

PLMSearch [22] used the released similarity function and domain filters. Each reference returned candidates sharing a Pfam clan with it, or all candidates if none or only a single near-identical sequence shared a clan. Candidates were ranked by their highest returned score.

### Whitening and embedding neighbourhoods

Principal component analysis was performed separately for each encoder on the same random sample of 60,000 background proteins drawn without replacement (Table S2). For whitening, the mean and covariance of each encoder’s embeddings were estimated from all 96,244 background proteins. Each embedding was centred by subtracting the mean and then multiplied by the inverse square root of the covariance matrix [52]. References and candidates underwent the same transformation, estimated without target sequences.

Raw and whitened embeddings were compared using the strongest one, two, three, four, five or eight reference matches. At four matches, the effect of whitening was calculated for each encoder and collection as the difference in normalized recovery@25 between whitened and raw embeddings (whitened minus raw, Fig. 3g).

For the ESM-C plots in Fig. 3a–c, the targets and 8,000 sampled background proteins were projected onto the principal components of the background. Distributions of similarity to the nearest reference were estimated using a Gaussian kernel. Each target was scored in its own fold and 3,000 background proteins were scored in every fold. The t-SNE analysis [53] included all targets and 6,000 background proteins and used cosine distance, a perplexity of 30 and principal-component initialization.

Neighbourhood analysis was restricted to the 544 Probata sequences. In both raw and whitened embedding spaces, the ten nearest neighbours of each protein were identified by cosine similarity outside its own group. The fraction of neighbours sharing the protein’s endpoint and the fraction retained after whitening were calculated per protein. Both measures were averaged within groups and then across groups with equal weight. The four antibiotic selections remained separate endpoints.

### Ranking candidates with fitted classifiers

An L2-regularized logistic classifier was fitted for each endpoint and held-out fold using the reference proteins as positives and 2,000 unlabelled proteins as the comparison class. A separate set of 2,000 unlabelled proteins supplied candidates for validation. Both sets came from an external collection excluding exact matches to the benchmark, controls and background. Before the collection was divided, close matches to benchmark sequences were removed using MMseqs2 (at least 90% identity over 80% of both sequences, sensitivity 7.5) and one representative was retained per group of near duplicates.

Classes were weighted equally, with equal total weight per positive group. Features were standardized using the training data. Ranking performance on groups held out within the training set determined the regularization parameter (*C* = 0.001, 0.01, 0.1 or 1). The fitted classifier then ranked candidates in the outer fold. For whitened classifiers, the background transformation preceded standardization for all training, validation and candidate proteins. All encoders used the same folds and comparison proteins.

### Searches with few or distant references

References were randomly ordered 100 times per fold. Each draw supplied the first 1, 2, 3, 4, 5, 10, 20 or 50 references, or all references if fewer were available (Fig. S1). All methods used the same subsets within each draw. The full reference set was also evaluated.

Each target was aligned globally to its references using Biopython PairwiseAligner (BLOSUM62, gap opening −10, gap extension −0.5). Identity was the fraction of aligned residue pairs that were identical, excluding gaps. To control for reference set size, the references below 30% identity to each target were compared with an equal number drawn at random without replacement from all its permitted references.

Each target was ranked separately using the same reference sets across methods. The 20 targets without eligible references counted as misses in both conditions. For phenylpyruvate reduction and fluorescence, random sampling was repeated 100 times for BLAST and ESM-C with the distant references fixed.

### Recovery and uncertainty

Recall at depth *k* was the fraction of targets in the first *k* positions of their respective searches. Unranked targets counted as misses. Normalized recovery@25 was the ratio of the number of targets recovered to the maximum that could fit in the shortlists. The five fluorescence folds contained 94, 20, 15, 15 and 14 targets, so at most 25 + 20 + 15 + 15 + 14 = 89 of 158 could be recovered. For every other endpoint, all targets could fit. Recovery was averaged across the four antibiotic endpoints before assigning equal weight to each of the four collections. In the target-specific searches (Fig. 4), each target could be recovered independently.

The shortlist depth of 25 was chosen after inspection of the initial results. The area under the full recovery curve was also calculated on a logarithmic rank axis (Figs. S2–S4). A target ranked *r* among *N* candidates contributed 100 log(*N*/*r*)/ log(*N*), with zero for unranked targets. Equal weight was given to endpoints in Fig. S2, collections in Fig. S3 and targets in the overall summaries in Fig. S4. The resistance column in Fig. S4c,d gives each of the four drug endpoints equal weight.

The 95% intervals were estimated by paired resampling. For neighbourhoods, groups were resampled 2,000 times. For the effects of whitening on four-match and fitted retrieval, groups were resampled 4,000 times within endpoints, keeping rankings and collection weights fixed. For distant references, the difference in the proportion of targets recovered was calculated for each of 2,000 resamples of the seven endpoints.

## Data and code availability

Probata v1.0.0 [50] is available on Zenodo (https://doi.org/10.5281/zenodo.25186455) under a CC BY 4.0 licence. The benchmark sequences, fold and dependency-group assignments, target and reference lists for all 33 searches, per-sequence experimental evidence and the unlabelled background are deposited there. The repository at https://github.com/Trhova/Probata includes anonymized rank counts for all 33 searches, counts for each reference draw and the data for each figure panel. The accompanying scripts (MIT licence) calculate retrieval statistics from these counts and redraw the figures.

## Author contributions (CRediT)

**T.H.V**. Conceptualization, Methodology, Data curation, Software, Formal analysis, Visualization, Writing – original draft.

**M.O.A.S**. Funding acquisition, Supervision, Writing – review & editing.

## Supplementary information

**Table S1.** Cohort construction and evidence for the seven endpoints. Each target is a distinct protein sequence. Related proteins and constructs form groups that were kept together in each split. The four antibiotic selections come from one collection. For resistance, selection could establish activity for a clone or pool of inserts, with the individual gene assigned by annotation.

| Endpoint | Targets | Groups | Folds | Evidence for inclusion |
|---|---|---|---|---|
| Phenylpyruvate reduction | 53 | 18 | 3 | Phenylpyruvate reduction measured for the nominated enzyme or fragment in one of 47 primary sources |
| Fluorescence | 158 | 27 | 5 | Fluorescence reported for the construct listed in FPbase |
| Bacteriocins | 100 | 86 | 5 | Activity of a named product linked to its encoded protein or precursor |
| *β*-lactams | 87 | 63 | 5 | Evidence of resistance linked to a gene in ResFinderFG |
| Tetracyclines | 48 | 25 | 5 | Evidence of resistance linked to a gene in ResFinderFG |
| Trimethoprim | 64 | 58 | 5 | Evidence of resistance linked to a gene in ResFinderFG |
| D-cycloserine | 34 | 27 | 5 | Evidence of resistance linked to a gene in ResFinderFG |
| **Total** | **544** | **304** | **33** |  |

**Table S2.** Variance explained by the first ten principal components. We fitted principal components separately for each encoder using the same 60,000 Swiss-Prot background proteins. Each cell gives the cumulative percentage of variance explained through the indicated component, with the percentage explained by that component alone in parentheses. Both values refer to mean-pooled embeddings before whitening.

| Component | ESM-C | ProstT5 | ESM-1b | ProtT5 |
|---|---|---|---|---|
| PC1 | 33.7 (33.7) | 20.1 (20.1) | 19.8 (19.8) | 8.1 (8.1) |
| PC2 | 42.8 (9.1) | 29.7 (9.5) | 25.7 (5.8) | 13.3 (5.2) |
| PC3 | 48.2 (5.4) | 36.8 (7.1) | 28.8 (3.1) | 18.1 (4.8) |
| PC4 | 53.0 (4.8) | 42.4 (5.6) | 31.6 (2.9) | 21.6 (3.5) |
| PC5 | 56.8 (3.8) | 46.3 (3.9) | 34.3 (2.6) | 24.2 (2.6) |
| PC6 | 59.9 (3.1) | 49.1 (2.7) | 36.3 (2.0) | 26.5 (2.3) |
| PC7 | 62.0 (2.1) | 51.6 (2.6) | 38.2 (1.9) | 28.6 (2.1) |
| PC8 | 63.8 (1.8) | 53.8 (2.1) | 40.0 (1.8) | 30.4 (1.8) |
| PC9 | 65.6 (1.8) | 55.6 (1.9) | 41.6 (1.6) | 32.1 (1.7) |
| PC10 | 67.1 (1.5) | 57.5 (1.8) | 43.0 (1.3) | 33.7 (1.6) |

**Figure S1.**
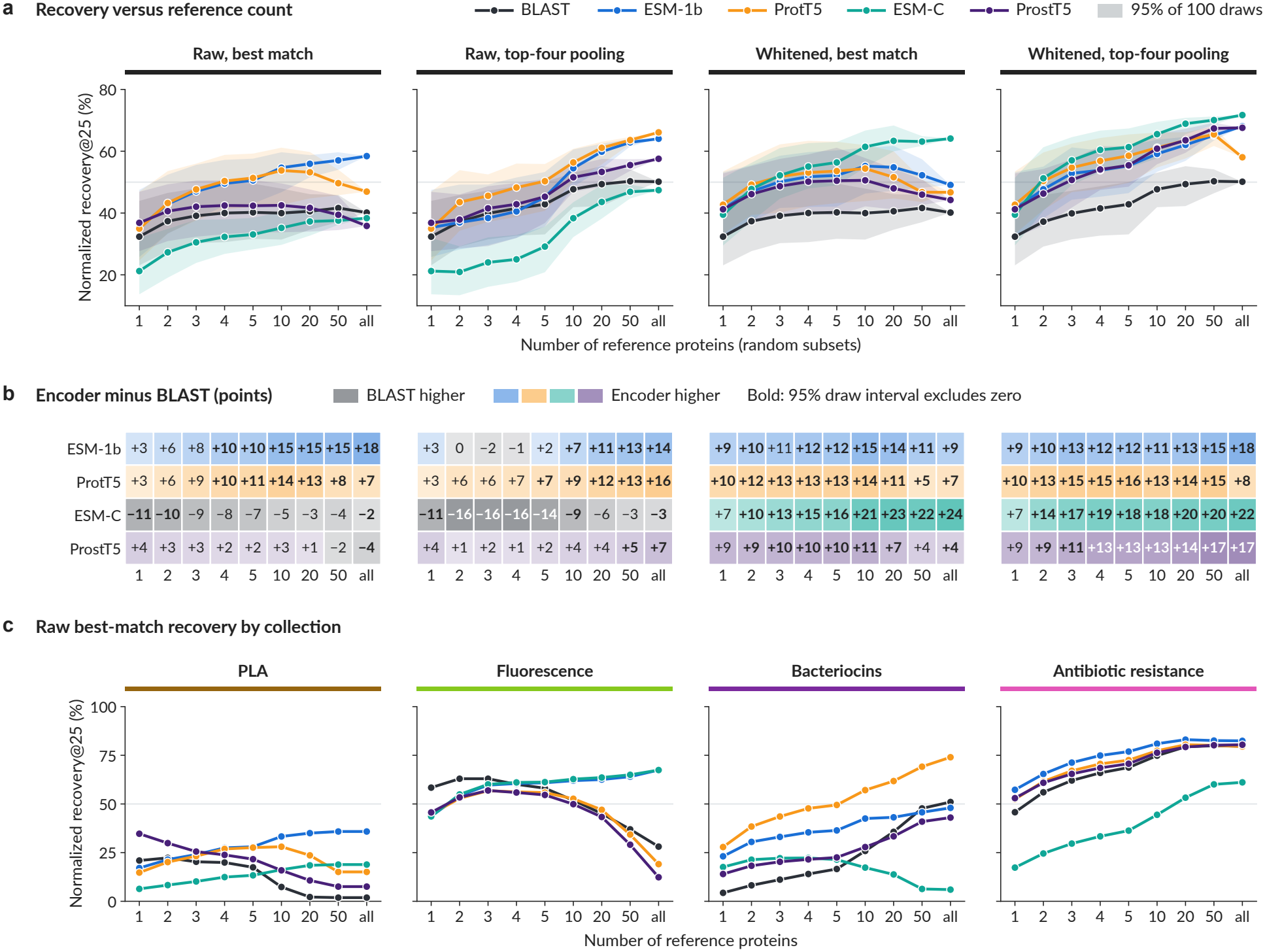
Recovery when each search is given few references. Panels a and b show four-collection recovery and the paired difference from BLAST across reference-set sizes. Panel c shows each collection under raw best-match scoring. Bands span the 2.5th–97.5th percentiles of 100 reference draws; all methods share each draw.

**Figure S2.**
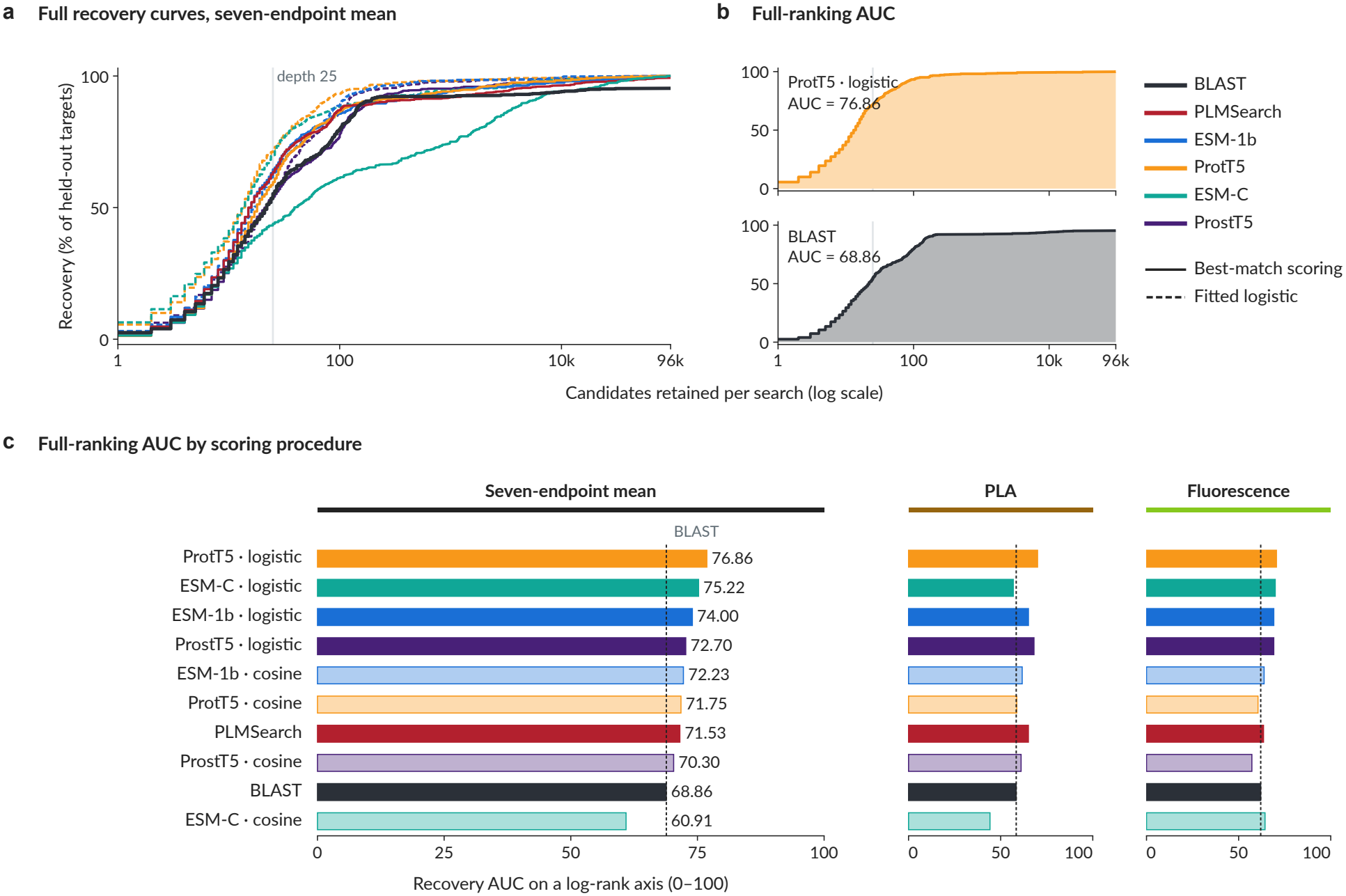
The same comparison without a chosen shortlist depth. Panel a shows seven-endpoint mean full recovery for the core procedures. Panel b illustrates log-rank area using fitted ProtT5 and BLAST. Panel c shows that area for the seven-endpoint mean, PLA and fluorescence. Each target is normalized by its own search size. The seven-endpoint mean weights each endpoint equally, including each of the four drug-specific resistance endpoints; it differs from the four-collection mean used in the main recovery comparison.

**Figure S3.**
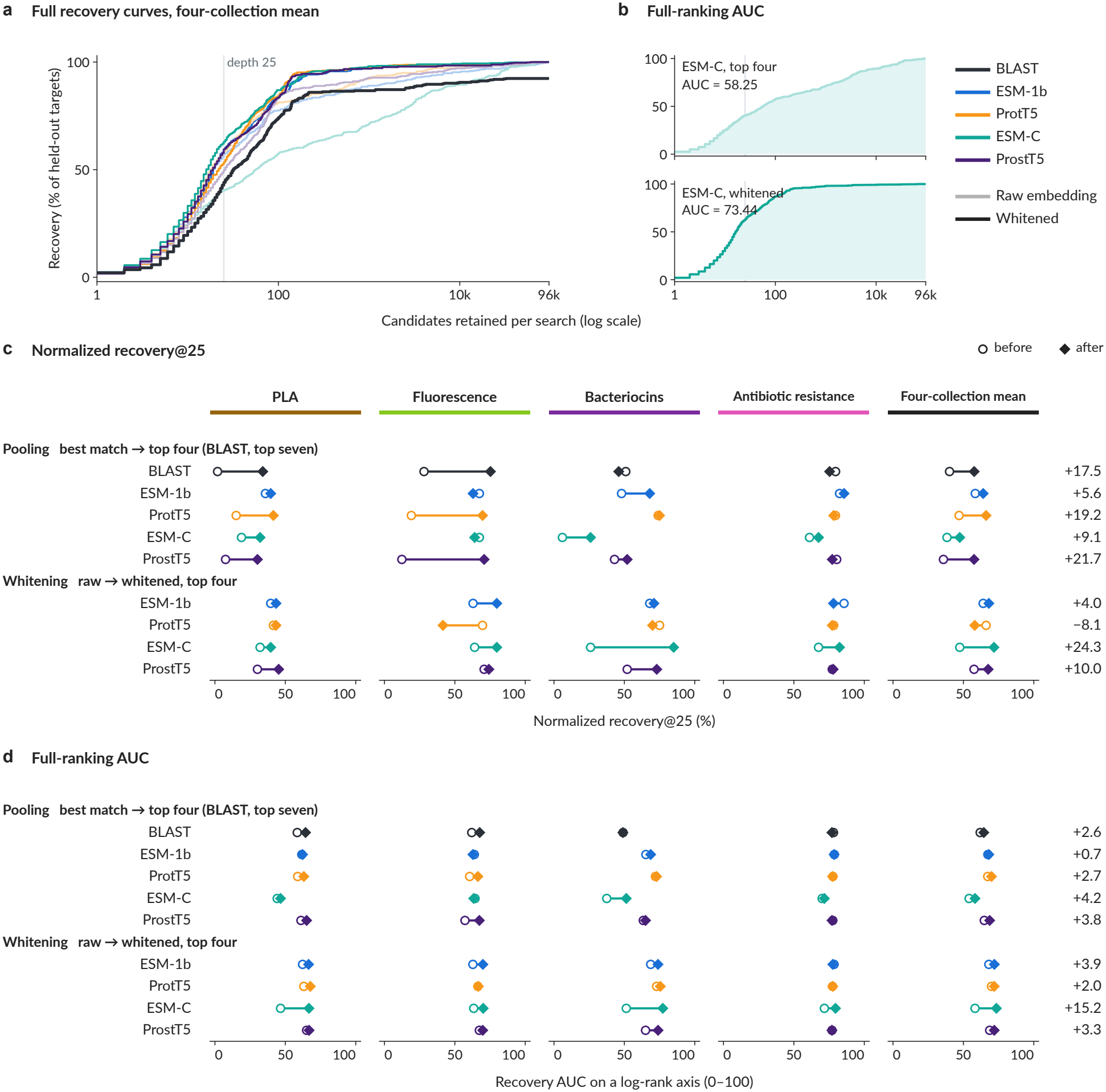
Reference pooling and whitening at rank 25 and across the full ranking. Panel a shows four-collection mean recovery using the four strongest matches for both BLAST and the PLMs. Panel b contrasts raw and whitened ESM-C areas. Panels c and d compare pooling and whitening at depth 25 and over the full ranking. Each dumbbell connects the starting rule (open circle) to the changed rule (filled diamond). Pooling compares best match with top four, or top seven for BLAST. Whitening compares raw with whitened top-four pooling. Numbers at right give the four-collection mean change in percentage points (panel c) or area units (panel d).

**Figure S4.**
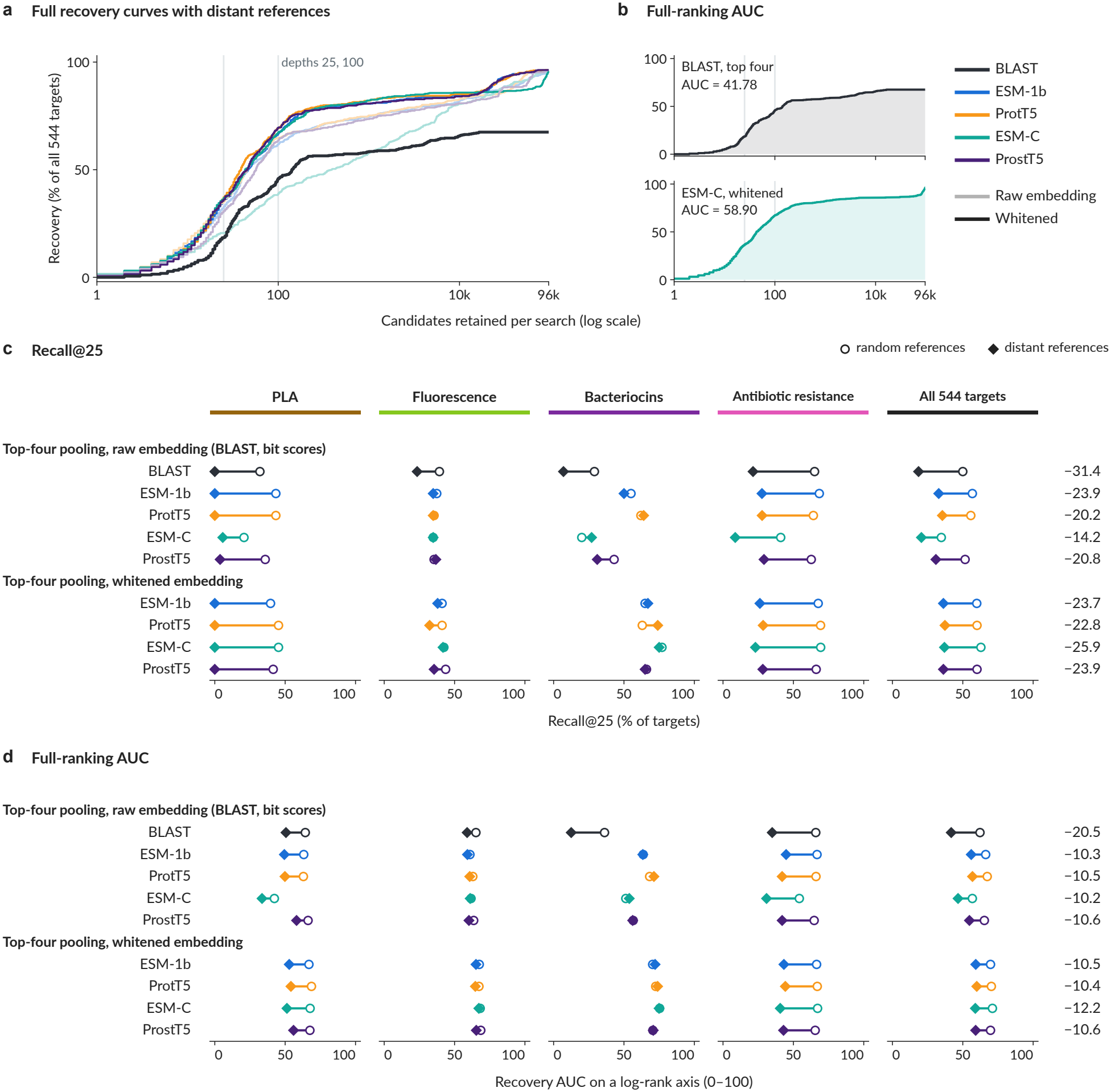
Distant references at rank 25 and across the full ranking. Panels a and b show full recovery with distant references, with each of 544 targets weighted equally. In panels c and d, each dumbbell connects size-matched random references (open circle) with distant references (filled diamond), holding the top-four scoring rule fixed. The resistance column weights the four drug endpoints equally. Panel c uses ordinary recall@25 and panel d the full log-rank area. Numbers at right give the change across all 544 targets in percentage points (panel c) or area units (panel d).

## References

1. Jun C et al. Discovery and characterization of a thermostable D-lactate dehydrogenase from Lactobacillus jensenii through genome mining. Process Biochemistry (2013). doi:10.1016/j.procbio.2012.11.013

2. Xu G-C et al. Enzymatic preparation of D-phenyllactic acid at high space-time yield with a novel phenylpyruvate reductase identified from Lactobacillus sp. CGMCC 9967. Journal of Biotechnology (2016). doi:10.1016/j.jbiotec.2015.12.011

3. Lambert TJ. FPbase: a community-editable fluorescent protein database. Nature Methods (2019). doi:10.1038/s41592-019-0352-8

4. Wu B, Zhong B, Zheng L, et al. Harnessing protein language model for structure-based discovery of highly efficient and robust PET hydrolases. Nature Communications 16, 6211 (2025). doi:10.1038/s41467-025-61599-z

5. de Crécy-Lagard V et al. A roadmap for the functional annotation of protein families: a community perspective. Database (2022). doi:10.1093/database/baac062

6. Ahmad S et al. The UniProt website API: facilitating programmatic access to protein knowledge. Nucleic Acids Research (2025). doi:10.1093/nar/gkaf394

7. Altschul SF et al. Gapped BLAST and PSI-BLAST: a new generation of protein database search programs. Nucleic Acids Research (1997). doi:10.1093/nar/25.17.3389

8. Zhang C, Freddolino L. A large-scale assessment of sequence database search tools for homology-based protein function prediction. Briefings in Bioinformatics (2024). doi:10.1093/bib/bbae349

9. O’Maille PE et al. Quantitative exploration of the catalytic landscape separating divergent plant sesquiterpene synthases. Nature Chemical Biology (2008). doi:10.1038/nchembio.113

10. Durairaj J et al. Uncovering new families and folds in the natural protein universe. Nature (2023). doi:10.1038/s41586-023-06622-3

11. Rost B. Twilight zone of protein sequence alignments. Protein Engineering, Design and Selection (1999). doi:10.1093/protein/12.2.85

12. Chothia C, Lesk AM. The relation between the divergence of sequence and structure in proteins. The EMBO Journal (1986). doi:10.1002/j.1460-2075.1986.tb04288.x

13. Lee KD et al. TM184C is a GPCR-like regulator of intercellular exchange and autophagy. Nature (2026). doi:10.1038/s41586-026-10993-8

14. Chen J et al. Structure-guided discovery of protein functions in plants. The Plant Cell (2026). doi:10.1093/plcell/koag022

15. Jaito N et al. Identification of novel metagenomic lipases through integrated structural and sequence-based analysis. PeerJ (2026). doi:10.7717/peerj.20462

16. Candido S et al. Language modeling materializes a world model of protein biology. bioRxiv (2026). doi:10.64898/2026.06.03.729735

17. Rives A et al. Biological structure and function emerge from scaling unsupervised learning to 250 million protein sequences. Proceedings of the National Academy of Sciences (2021). doi:10.1073/pnas.2016239118

18. Elnaggar A et al. ProtTrans: Toward understanding the language of life through self-supervised learning. IEEE Transactions on Pattern Analysis and Machine Intelligence (2022). doi:10.1109/TPAMI.2021.3095381

19. Lin Z et al. Evolutionary-scale prediction of atomic-level protein structure with a language model. Science (2023). doi:10.1126/science.ade2574

20. Heinzinger M, Weissenow K, Gomez Sanchez J, Henkel A, Mirdita M, Steinegger M, Rost B. Bilingual language model for protein sequence and structure. NAR Genomics and Bioinformatics. 2024;6:lqae150. doi:10.1093/nargab/lqae150

21. Wu C, Zhang H, Chen L. Evaluation of protein sequence retrieval via protein language model embeddings and FAISS. Computational Biology and Chemistry, published online 2026. doi:10.1016/j.compbiolchem.2026.109411

22. Liu W et al. PLMSearch: Protein language model powers accurate and fast sequence search for remote homology. Nature Communications (2024). doi:10.1038/s41467-024-46808-5

23. Kaminski K et al. pLM-BLAST: distant homology detection based on direct comparison of sequence representations from protein language models. Bioinformatics (2023). doi:10.1093/bioinformatics/btad579

24. Hong L et al. Fast, sensitive detection of protein homologs using deep dense retrieval. Nature Biotechnology (2025). doi:10.1038/s41587-024-02353-6

25. Heinzinger M et al. Contrastive learning on protein embeddings enlightens midnight zone. NAR Genomics and Bioinformatics (2022). doi:10.1093/nargab/lqac043

26. Yu T et al. Enzyme function prediction using contrastive learning. Science (2023). doi:10.1126/science.adf2465

27. Su J et al. A trimodal protein language model enables advanced protein searches. Nature Biotechnology (2026). doi:10.1038/s41587-025-02836-0

28. Kabir A, Moldwin A, Bromberg Y, Shehu A. In the twilight zone of protein sequence homology: do protein language models learn protein structure? Bioinformatics Advances (2024). doi:10.1093/bioadv/vbae119

29. Sathyamoorthy R, Puri M. Protein Language Models Outperform BLAST for Evolutionarily Distant Enzymes: A Systematic Benchmark of EC Number Prediction. bioRxiv (2026). doi:10.64898/2026.03.31.715487

30. Wiegand S, Kaster A-K. Deciphering functional dark matter: Machine and deep learning-based processing of protein embeddings enables targeted function discoveries. bioRxiv (2026). doi:10.64898/2026.05.29.728830

31. Liu Y et al. Benchmarking protein sequence and structure search methods for remote homology detection. Genome Biology (2026). doi:10.1186/s13059-026-04201-z

32. Mahood EH, Komorníková N, Pluskal T, Chatterjee P. Rethinking benchmarks and models for enzyme specificity prediction. arXiv (2026). 2607.05084

33. Hakim SA, Roy K, Rahman MS. Isotropy and Geometry of Pretrained Protein LMs. ICML Workshop on Multi-modal Foundation Models and Large Language Models for Life Sciences (2025). 2510.10655

34. Bouras G, Edwards RA. Know thy neighbour: benchmarking protein language model embedding-based annotation reveals anisotropy substantially impacts retrieval. bioRxiv (2026); NeurIPS 2026 Workshop “I Can’t Believe It’s Not Better”: Failure Modes of AI in Biology. doi:10.64898/2026.11.13.766344

35. Hilbert BJ et al. Structure-guided design of a high affinity inhibitor to human CtBP. ACS Chemical Biology (2015). doi:10.1021/cb500820b

36. Gschwind R et al. ResFinderFG v2.0: a database of antibiotic resistance genes obtained by functional metagenomics. Nucleic Acids Research (2023). doi:10.1093/nar/gkad384

37. Wang Q et al. Structural basis for calcium sensing by GCaMP2. Structure (2008). doi:10.1016/j.str.2008.10.008

38. Simon E, Zou J. InterPLM: discovering interpretable features in protein language models via sparse autoencoders. Nature Methods (2025). doi:10.1038/s41592-025-02836-7

39. Omelchenko MV et al. Non-homologous isofunctional enzymes: A systematic analysis of alternative solutions in enzyme evolution. Biology Direct 5, 31 (2010). doi:10.1186/1745-6150-5-31

40. de Boer RM et al. Tryptophanase Mining and Characterization toward the Biological Production of Indole Derivatives. ACS Omega 11, 14909–14918 (2026). doi:10.1021/acsomega.5c11382

41. Notin P et al. ProteinGym: Large-Scale Benchmarks for Protein Fitness Prediction and Design. Advances in Neural Information Processing Systems 36 (2023). doi:10.52202/075280-2810

42. Dallago C et al. FLIP: Benchmark tasks in fitness landscape inference for proteins. NeurIPS Datasets and Benchmarks 1 (2021). https://datasets-benchmarks-proceedings.neurips.cc/paper_files/paper/2021/hash/2b44928ae11fb9384c4cf38708677c48-Abstract-round2.html

43. Yang J et al. CARE: a Benchmark Suite for the Classification and Retrieval of Enzymes. Advances in Neural Information Processing Systems 37 (NeurIPS 2024) Datasets and Benchmarks Track (2024). doi:10.52202/079017-0101

44. Littmann M et al. Embeddings from deep learning transfer GO annotations beyond homology. Scientific Reports (2021). doi:10.1038/s41598-020-80786-0

45. Hoang M, Singh M. Locality-aware pooling enhances protein language model performance across varied applications. Bioinformatics 41, btaf178 (2025). doi:10.1093/bioinformatics/btaf178

46. Bikias T, Stamkopoulos E, Reddy ST. PLMFit: benchmarking transfer learning with protein language models for protein engineering. Briefings in Bioinformatics 26, bbaf381 (2025). doi:10.1093/bib/bbaf381

47. Fisher BF et al. Site-Selective C–H Halogenation Using Flavin-Dependent Halogenases Identified via Family-Wide Activity Profiling. ACS Central Science 5, 1844–1856 (2019). doi:10.1021/acscentsci.9b00835

48. Paton AE et al. Connecting chemical and protein sequence space to predict biocatalytic reactions. Nature 646 (2025). doi:10.1038/s41586-025-09519-5

49. Warwick Vesztrocy A, Dessimoz C. Benchmarking gene ontology function predictions using negative annotations. Bioinformatics (2020). doi:10.1093/bioinformatics/btaa466

50. Vaaben TH, Sommer MOA. Probata: a benchmark for activity-directed protein retrieval. Version 1.0.0. Zenodo (dataset, 2026). doi:10.5281/zenodo.25186455

51. Biohub. ESMC-6B-sae-layer60-k64-codebook16384. Hugging Face (model card). https://huggingface.co/biohub/ESMC-6B-sae-layer60-k64-codebook16384

52. Su J, Cao J, Liu W, Ou Y. Whitening Sentence Representations for Better Semantics and Faster Retrieval. arXiv (2021). 2103.15316

53. van der Maaten L, Hinton G. Visualizing data using t-SNE. Journal of Machine Learning Research (2008). https://www.jmlr.org/papers/v9/vandermaaten08a.html

